# Thermal Cycling Stimulation Enhances the Anticancer Effects of Erdafitinib and Attenuates FGFR1/AKT/ERK Signaling in Non-Small Cell Lung Cancer Cells

**DOI:** 10.64898/2026.12.05.771638

**Authors:** Hsu-Hsiang Liu, Yu-Wei Wang, Yi Kung, Guan-Bo Lin, Chih-Yu Chao

**Affiliations:** Laboratory for Medical Physics and Biomedical Engineering, Graduate Institute of Applied Physics, National Taiwan University, Taipei 106319, Taiwan; Molecular Imaging Center, National Taiwan University, Taipei 106038, Taiwan; Laboratory for Medical Physics and Biomedical Engineering, Graduate Institute of Physics, National Taiwan University, Taipei 106319, Taiwan

## Abstract

Non-small cell lung cancer (NSCLC) continues to be a leading cause of cancer-related mortality, with treatment resistance limiting the success of current therapies. Fibroblast growth factor receptor (FGFR) inhibitors like erdafitinib (ERDA) have been developed as targeted cancer treatments, but their effectiveness in NSCLC is still limited, and higher doses may lead to increased side effects. Therefore, new combination approaches are needed to enhance the anticancer effects of FGFR-targeted therapies. In this study, we investigated the potential of thermal cycling stimulation (TCS) to enhance the anticancer effects of ERDA in NSCLC cells. Our findings demonstrated that combining ERDA with TCS synergistically decreased the viability of A549 cells and reduced the half-maximal inhibitory concentration (IC_50_) of ERDA, while exerting minimal cytotoxic effects on normal lung fibroblasts. Furthermore, the combination of low-dose ERDA and TCS significantly inhibited colony formation, induced apoptosis, triggered G2/M cell cycle arrest, and reduced the migratory and invasive capabilities of A549 cells. At the molecular level, the combined treatment significantly decreased FGFR1 phosphorylation and attenuated downstream AKT and ERK signaling pathways. These results suggest that TCS enhances the *in vitro* anticancer activity of ERDA through the inhibition of FGFR1-mediated pro-survival signaling pathways. Overall, we find that ERDA combined with TCS may offer a promising strategy to sensitize NSCLC cells to FGFR-targeted therapy. Further studies are warranted to determine the translational potential of this combinatorial strategy for enhancing the efficacy of FGFR-targeted interventions in NSCLC.

## Introduction

Lung cancer remains the leading cause of cancer-related mortality worldwide. Recent statistics reveal that the annual number of deaths attributable to lung cancer surpasses earlier estimates, reaching approximately 1.8 million fatalities per year [1]. Lung cancer is histologically classified into small cell lung cancer (SCLC) and non-small cell lung cancer (NSCLC), with NSCLC constituting approximately 85% of all diagnosed cases [2]. Despite progress in targeted treatments and immunotherapy improving clinical outcomes, the prognosis for patients with advanced NSCLC remains poor, primarily due to the emergence of therapeutic resistance and incomplete tumor eradication [3,4]. Thus, there is an urgent need to develop more effective treatment strategies, particularly those employing combination approaches aimed at targeting key molecular pathways.

Among the oncogenic drivers implicated in NSCLC, the fibroblast growth factor receptor (FGFR) signaling pathway has been identified as a crucial regulator of tumor progression and resistance to treatment [5,6]. FGFR activation stimulates downstream signaling cascades such as PI3K/AKT and MAPK/ERK pathways, which jointly regulate cell proliferation, survival, cell motility, angiogenesis, cell cycle progression, and epithelial–mesenchymal transition (EMT), thereby facilitating tumor growth and metastatic dissemination [7–9]. Genetic and expression alterations in FGFR family members have been observed in NSCLC, with FGFR1 dysregulation occurring with higher frequency, especially in squamous cell carcinoma [10–12]. Elevated FGFR1 expression correlates with adverse clinical outcomes and may play a role in resistance to targeted therapies by activating downstream signaling pathways [10,13,14].

Given the important role of FGFR in the progression of NSCLC and the development of therapeutic resistance, targeting this signaling pathway has emerged as a promising therapeutic approach. The treatment paradigm for FGFR-driven malignancies has been notably advanced by the development of small-molecule tyrosine kinase inhibitors (TKIs), culminating in the FDA approval of erdafitinib, the first FGFR inhibitor authorized for use in patients with FGFR-altered urothelial carcinoma [15–17]. Erdafitinib (ERDA) selectively inhibits the intracellular kinase domains of FGFR and has shown significant clinical effectiveness by attenuating FGFR phosphorylation and its downstream signaling cascades [18–20]. However, the clinical application of ERDA is often limited due to its narrow therapeutic window. This limitation arises because FGFR signaling not only functions as an oncogenic driver in tumor cells but also plays critical roles in maintaining normal physiological processes in healthy tissues [21,22]. Consequently, systemic inhibition of FGFR signaling can lead to mechanism-based toxicities by disrupting these essential physiological functions [14,23]. Administration of FGFR inhibitors has been associated with adverse effects such as hyperphosphatemia, stomatitis, nail toxicity, and dry eye syndrome [24–28]. These toxicities adversely affect treatment tolerability and often necessitate dose reductions or treatment discontinuation, thereby compromising overall therapeutic efficacy [15,26]. In light of these challenges, combination therapeutic strategies have garnered increasing interest as viable means to overcome the limitations inherent to monotherapy. Such approaches aim to circumvent adaptive resistance, enhance anticancer efficacy, and achieve similar or better anticancer effects at lower doses of individual agents, potentially reducing treatment-related side effects.

Among these approaches, the integration of non-pharmacological modalities with targeted therapies has emerged as a promising strategy to enhance therapeutic efficacy while minimizing systemic toxicity. One such approach, hyperthermia has garnered increasing interest as an adjuvant modality in cancer therapy, owing to its capacity to influence multiple cellular mechanisms implicated in tumor progression [29,30]. Exposure to elevated temperatures triggers a range of cellular stress responses, including the accumulation of reactive oxygen species, protein misfolding, mitochondrial dysfunction, and disruption of DNA repair processes [31–33]. These stress reactions can make cancer cells more vulnerable to anticancer drugs and increase their sensitivity to treatment. At the molecular level, hyperthermia has been shown to modulate key oncogenic signaling pathways, especially the PI3K/AKT and MAPK/ERK pathways, which are crucial for tumor cell growth, survival, resistance to apoptosis, and cell cycle regulation [33–35]. Inhibiting these pathways can shift the intracellular signaling from pro-survival toward pro-apoptotic states, thus potentiating anticancer effects. In addition to their roles in tumor growth, the PI3K/AKT and MAPK/ERK signaling pathways are also essential in governing epithelial–mesenchymal transition (EMT), cytoskeletal remodeling, cell motility, and extracellular matrix degradation, all of which facilitate tumor migration and invasion [36,37]. Therefore, modulation of these signaling pathways by hyperthermia may not only promote apoptosis and cell cycle arrest but also attenuate metastatic potential in cancer cells.

Previous research has indicated that hyperthermia-based interventions can potentiate the sensitivity of tumor cells to targeted therapies by modulating pro-survival signaling pathways [29,38]. Given the established association between FGFR activation and AKT and ERK signaling pathways in NSCLC, the integration of thermal modulation with FGFR inhibition represents a plausible strategy to augment anticancer effects while reducing reliance on high-dose drug administration [39,40]. Thermal cycling stimulation (TCS), which involves alternating heating and cooling phases, has been proposed as a method of controlled thermal modulation [41]. Compared to continuous hyperthermia, TCS may reduce overall thermal exposure while maintaining the sensitization effects induced by thermal stress. Our previous work has shown that TCS can enhance therapeutic outcomes with comparatively low cytotoxicity toward normal cells, thereby supporting its application as a sensitizing approach in cancer treatment [38,42,43].

In the study, we evaluated the capacity of TCS to enhance the *in vitro* anticancer effects of ERDA in NSCLC cells. We investigated the effects of ERDA combined with TCS on cell viability, colony formation, apoptosis, cell cycle progression, migration, and invasion. Additionally, we examined the resultant alterations in the phosphorylation of FGFR1, AKT, and ERK by the combined treatment. The study aimed to clarify whether TCS could function as an effective sensitizing approach to enhance FGFR-targeted treatments in NSCLC cells.

## Results

### ERDA combined with TCS enhances growth inhibition in NSCLC cells while having comparatively minimal effects on the viability of normal lung fibroblasts

To investigate whether TCS enhances the anticancer effects of ERDA, A549 NSCLC cells were treated with different concentrations of ERDA with or without TCS. Cell viability was assessed 48 h post-treatment using the MTT assay. The data demonstrated that ERDA decreased A549 cell viability in a dose-dependent manner within the concentration range of 0–20 μM, yielding an IC_50_ value of 8.02 μM (95% confidence interval (CI): 7.45 to 8.66 μM) at 48 h after treatment. When combined with TCS, ERDA further reduced cell viability at all tested concentrations and lowered the IC_50_ of ERDA to 4.36 μM (95% CI: 3.94 to 4.82 μM), indicating that TCS enhances the ERDA-induced cytotoxic effect in A549 cells (Figure 1A and B). To further assess the interaction between ERDA and TCS, synergy was evaluated using the Bliss independence model, where positive Bliss scores indicate synergistic effects. The analysis showed positive synergy scores across all tested nonzero ERDA concentrations, confirming a synergistic interaction between ERDA and TCS according to the Bliss model (Table 1).

**Figure 1.**
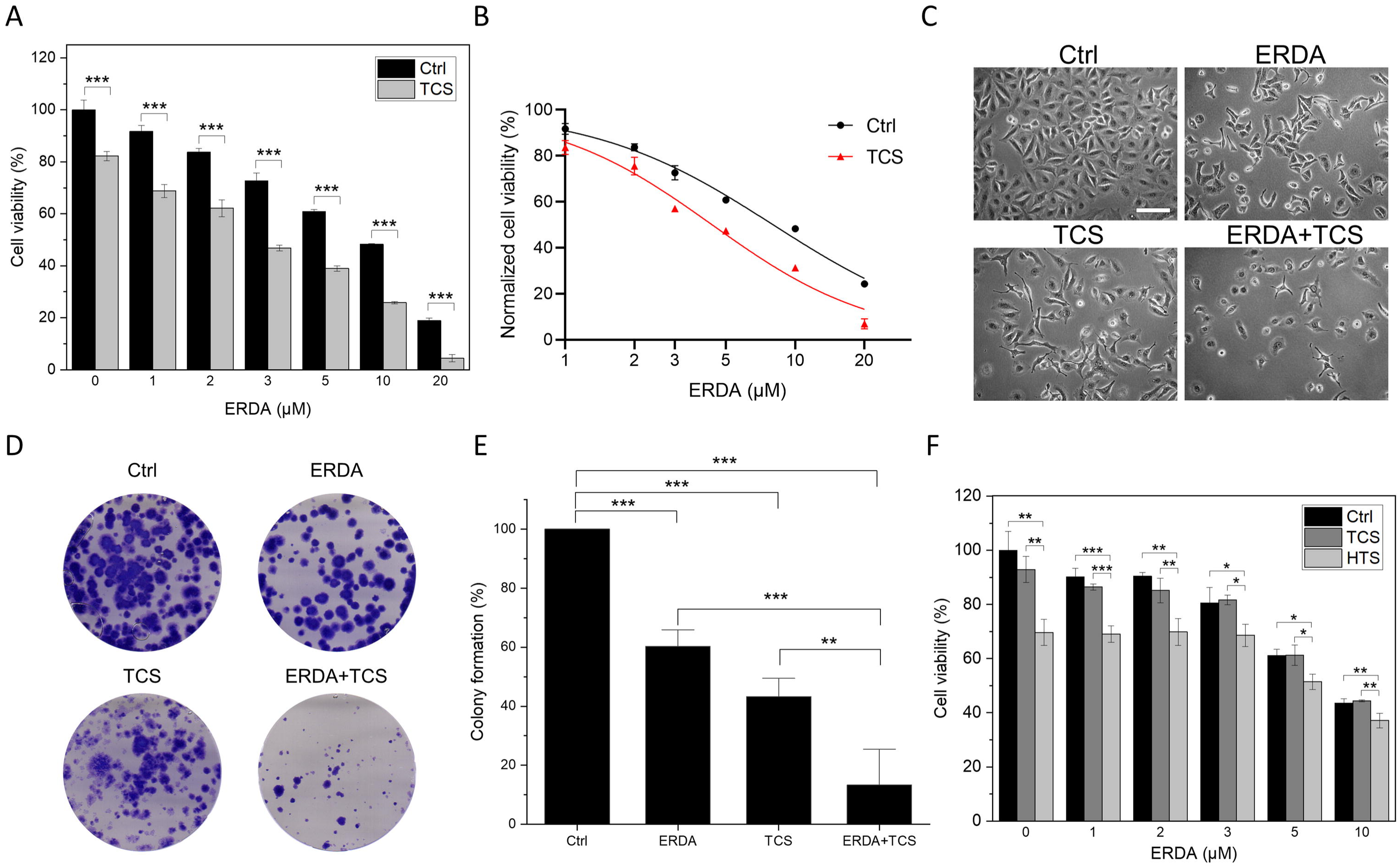
TCS enhances the anticancer effect of ERDA in A549 NSCLC cells while having relatively minimal impact on the viability of normal lung fibroblasts. (A) The dose-dependent effects of ERDA (0–20 μM), administered alone or in combination with TCS, on the viability of A549 cells at 48 h after treatment, as assessed by the MTT assay. (B) Nonlinear dose-response curves used to determine the IC_50_ values for ERDA alone and in combination with TCS in A549 cells. (C) Representative phase-contrast microscopy images showing morphological changes in A549 cells at 48 h after treatment with TCS, ERDA (3 μM), or their combination. Scale bar: 100 μm. (D) Representative images showing colony formation in A549 cells after treatment with TCS, ERDA (3 μM), or their combination. (E) Quantification analysis of colony numbers derived from the colony formation assay. (F) Effects of ERDA (0–10 μM), administered alone or in combination with TCS or HTS, on the viability of normal lung fibroblast IMR-90 cells at 48 h after treatment, as determined by the MTT assay. In panels A and F, 0 μM ERDA corresponds to the vehicle control, TCS alone, or HTS alone, as indicated. Data are expressed as mean ± standard deviation (SD) from three independent experiments. IC_50_ values were calculated using GraphPad Prism 9 software. For each ERDA concentration, differences between the indicated treatment groups were evaluated using one-way analysis of variance (ANOVA) followed by Tukey’s post hoc test. Statistical significance is indicated as \**p* < 0.05, \*\**p* < 0.01, \*\*\**p* < 0.001.

**Table 1.** Synergistic interaction between ERDA and TCS in A549 cells evaluated using the Bliss independence model.

| **ERDA (μM)** | **ERDA inhibition** | **TCS inhibition** | **E<sub>observed</sub>** | **E<sub>Bliss</sub>** | **Bliss score** |
|---|---|---|---|---|---|
| **0** | 0.000±0.037 | 0.178±0.018 | 0.178±0.018 | 0.178±0.044 | 0.000±0.030 |
| **1** | 0.083±0.023 |  | 0.313±0.025 | 0.246±0.011 | 0.067±0.015* |
| **2** | 0.164±0.015 |  | 0.379±0.032 | 0.313±0.012 | 0.066±0.021* |
| **3** | 0.274±0.031 |  | 0.532±0.011 | 0.403±0.016 | 0.129±0.020** |
| **5** | 0.393±0.009 |  | 0.611±0.010 | 0.501±0.003 | 0.110±0.008** |
| **10** | 0.518±0.003 |  | 0.743±0.004 | 0.604±0.011 | 0.139±0.011** |
| **20** | 0.757±0.012 |  | 0.942±0.018 | 0.800±0.014 | 0.142±0.004*** |

Data are presented as mean ± SD from three independent experiments (*n* = 3). Positive Bliss scores indicate synergistic interactions (see Materials and Methods for calculation details). Statistical significance was evaluated using a two-tailed one-sample *t*-test against zero. Statistical significance is indicated as \**p* < 0.05, \*\**p* < 0.01, \*\*\**p* < 0.001; ns indicates not significant.

Morphological assessment of A549 cells via inverted optical microscope revealed that the combined ERDA and TCS treatment induced more pronounced cellular alterations compared to either single treatment. These changes included decreased cell density, cell shrinkage, cellular fragmentation, and loss of cellular integrity (Figure 1C), further substantiating the enhanced inhibitory effect of the combination treatment on A549 cells. In addition to short-term cell viability, the long-term proliferative capability of A549 cells was assessed using a colony formation assay. Compared to the control group, treatment with ERDA or TCS alone moderately reduced colony formation, lowering colony numbers to 60.2% and 43.2% of the control level, respectively. However, co-treatment with ERDA and TCS markedly diminished colony numbers to 13.4%, accompanied by a notable reduction in colony size (Figure 1D and E). This pronounced inhibitory effect in the combination group compared to either single treatment indicates that TCS significantly enhances ERDA’s capability to suppress colony formation in A549 cells.

To assess the relative effect of the combined treatment on normal lung cells, normal lung fibroblast IMR-90 cells were exposed to ERDA either alone or in combination with TCS or continuous hyperthermia stimulation (HTS). ERDA treatment alone or in conjunction with TCS exhibited relatively modest effects on IMR-90 cell viability at low to moderate ERDA concentrations, particularly at 3 μM, which was used for subsequent functional experiments (Figure 1F). At equivalent ERDA concentrations, continuous HTS induced a more pronounced reduction in IMR-90 cell viability compared to TCS, indicating that intermittent thermal cycling exerts a lesser effect on normal lung fibroblast viability than continuous heating under the experimental conditions. Nevertheless, at higher ERDA concentrations, particularly between 5 and 10 μM, IMR-90 cell viability significantly dropped regardless of whether ERDA was administered alone or combined with TCS. Therefore, 3 μM ERDA was selected for subsequent experiments to minimize adverse effects on normal lung fibroblasts while maintaining the anticancer effectiveness of the combined treatment.

Based on these findings, supplementary MTT assays were conducted on A549, H460, and IMR-90 cells to investigate the temporal effects of ERDA and TCS and to determine whether the sensitizing effect could be observed in another NSCLC cell line. While the 48 h viability data for A549 and IMR-90 cells are presented in Figure 1, the supplementary results in Figure S1 include the corresponding data at 24 and 72 h for A549 and IMR-90 cells, as well as the 24, 48, and 72 h data for H460 cells. The findings demonstrated that the combination of ERDA and TCS caused a greater reduction in cell viability than either treatment alone in both A549 and H460 cells, particularly at later time points, whereas IMR-90 cells exhibited reduced sensitivity to ERDA and/or TCS under the same treatment conditions. These additional results further confirm that TCS enhances ERDA-induced growth inhibition in NSCLC cells while exerting comparatively limited effects on the viability of normal lung fibroblasts.

### ERDA combined with TCS induces apoptosis and modulates apoptosis-related proteins in A549 cells

To investigate whether the increased growth inhibition caused by the combined treatment of ERDA and TCS is linked to apoptosis, apoptotic cells were assessed via flow cytometry using Annexin V–fluorescein isothiocyanate (FITC)/propidium iodide (PI) double staining. As shown in Figure 2A and B, treatment with either ERDA or TCS alone resulted in a moderate increase in apoptotic cells compared to the control group. However, the combined treatment of ERDA and TCS markedly elevated the proportion of apoptotic cells. Specifically, the percentage of apoptotic cells increased from 6.8% in the control group to 10.0% and 15.8% after ERDA or TCS treatment alone, respectively, and further increased to 27.1% with the combined treatment. Notably, both early and late apoptotic cell populations were augmented in the ERDA+TCS group, indicating that the combination substantially enhances apoptotic cell death in A549 cells.

**Figure 2.**
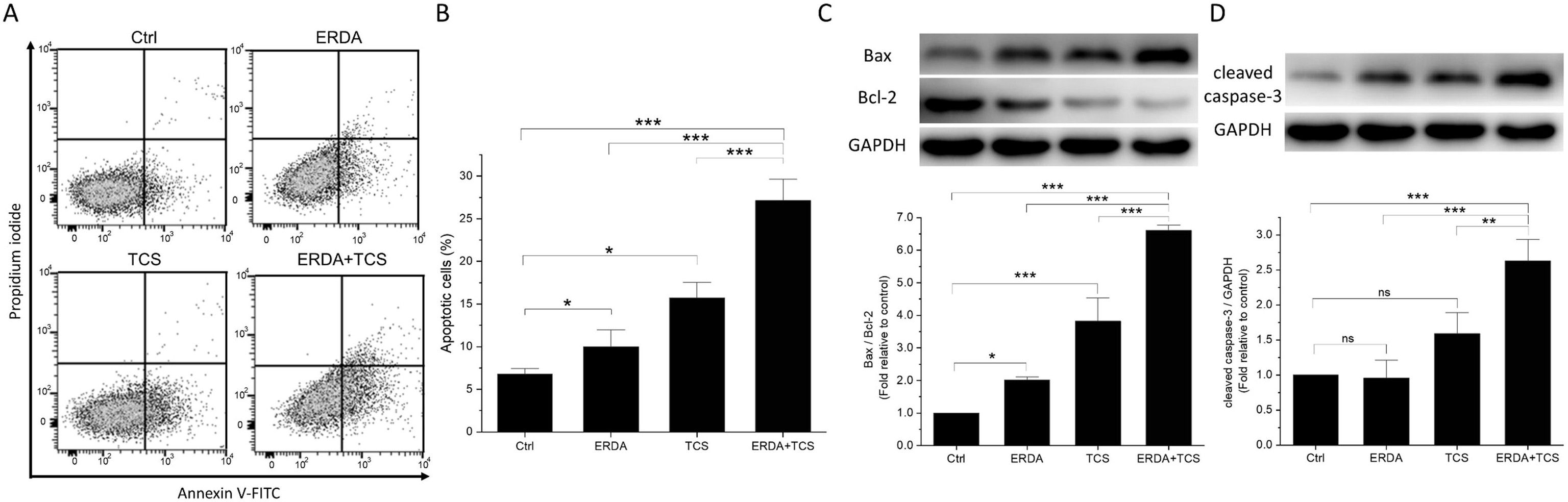
ERDA combined with TCS induces apoptosis and regulates apoptosis-related proteins in A549 cells. (A) Representative flow cytometric analysis of apoptosis in A549 cells subjected to ERDA and/or TCS treatment using Annexin V-FITC/PI double staining. (B) Quantitative assessment of apoptotic cell populations after the indicated treatments. (C) Western blot analysis displaying the expression levels of Bax and Bcl-2 proteins in A549 cells treated with ERDA and/or TCS, with GAPDH serving as the loading control. The lower panel presents the quantified Bax/Bcl-2 ratio normalized to the control group. (D) Western blot analysis of cleaved caspase-3 expression after the indicated treatments, with GAPDH as the loading control. The lower panel provides a quantitative evaluation of cleaved caspase-3 levels normalized to the control group. Data are expressed as the mean ± SD from three independent experiments. Statistical differences were assessed using one-way ANOVA followed by Tukey’s post hoc test. Statistical significance is indicated as \**p* < 0.05, \*\**p* < 0.01, \*\*\**p* < 0.001; ns indicates not significant.

To further explore molecular changes related to apoptosis induced by ERDA and TCS, the expression levels of Bax, Bcl-2, and cleaved caspase-3 proteins were examined by western blot analysis. As shown in Figure 2C, treatment with either ERDA or TCS alone modestly upregulated Bax expression and downregulated Bcl-2 expression, whereas the combined treatment markedly increased Bax levels and further reduced Bcl-2 expression. Quantitative analysis revealed that the Bax/Bcl-2 ratio increased from 1.00 in the control group to 2.02 and 3.83 in the ERDA and TCS single-treatment groups, respectively, and was further elevated to 6.61 in the combined ERDA and TCS group. This pronounced increase in the combination group suggests a shift in the balance of apoptosis-regulatory proteins toward a pro-apoptotic state. Additionally, as shown in Figure 2D, cleaved caspase-3 expression was substantially enhanced following the combined treatment compared to either treatment alone. Quantification of western blot data showed that cleaved caspase-3 levels increased to approximately 2.6-fold relative to the control after combined treatment, whereas ERDA or TCS treatment alone induced only modest, non-significant changes. Collectively, these results indicate that ERDA combined with TCS promotes apoptotic cell death in A549 cells, which is associated with modulation of mitochondrial apoptosis-related proteins and activation of caspase-3.

### ERDA combined with TCS induces G2/M arrest and modulates cell cycle-related proteins in A549 cells

To determine whether the enhanced growth inhibition induced by the combined ERDA and TCS treatment correlates with alterations in cell cycle progression, A549 cells were treated with ERDA, TCS, or their combination, followed by PI staining and flow cytometric analysis. Representative histograms of cell cycle distribution are shown in Figure 3A, and the quantitative analysis is presented in Figure 3B. Compared to the control group, the combined ERDA and TCS treatment significantly decreased the proportion of cells in the G0/G1 phase from 61.1% to 51.2%, while substantially increasing the proportion of cells in the G2/M phase from 9.1% to 28.6%. In contrast, treatment with ERDA or TCS alone caused only modest shifts in cell cycle distribution, with the G2/M phase population rising to 10.3% and 14.7%, respectively. These results indicate that the combination of ERDA and TCS substantially promotes accumulation of A549 cells in the G2/M phase.

**Figure 3.**
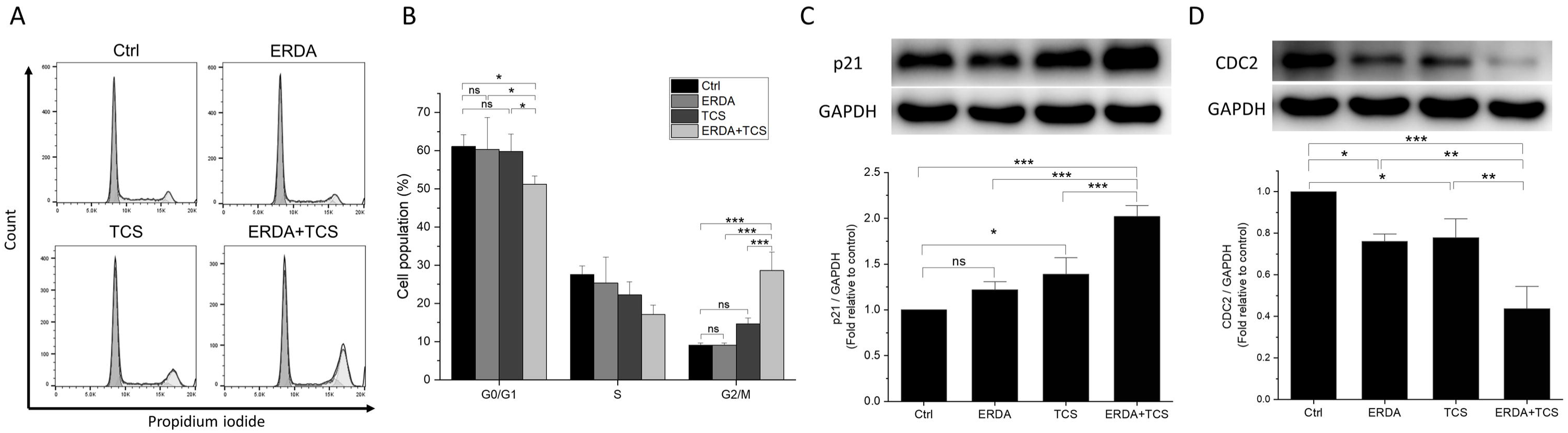
ERDA combined with TCS induces G2/M phase cell cycle arrest associated with p21 upregulation and CDC2 downregulation in A549 cells. (A) Representative histograms showing the distribution of the cell cycle phases in A549 cells analyzed by PI staining and flow cytometry following treatment with ERDA, TCS, or their combination. (B) Quantitative assessment of the proportion of cells in the G0/G1, S, and G2/M phases under the indicated treatment conditions. (C) Representative western blot bands and corresponding quantitative analysis of p21 protein levels. (D) Representative western blot bands and corresponding quantitative analysis of CDC2 protein levels. GAPDH was used as the loading control, and protein expression levels were normalized relative to the untreated control group. Data are expressed as mean ± SD from three independent experiments. Statistical differences between the treatment groups were evaluated using one-way ANOVA followed by Tukey’s post hoc test. Statistical significance is indicated as \**p* < 0.05, \*\**p* < 0.01, \*\*\**p* < 0.001; ns indicates not significant.

To further explore the molecular mechanisms underlying the G2/M arrest, the expression levels of key cell cycle regulatory proteins were assessed via western blot analysis. As shown in Figure 3C and D, co-treatment with ERDA and TCS significantly upregulated p21 protein levels and markedly downregulated CDC2 levels compared to the control and single-treatment groups. Quantitative analysis revealed that p21 expression induced by the combined treatment was elevated to approximately 2.02-fold relative to the control group, while ERDA or TCS alone increased p21 expression to approximately 1.22-fold and 1.39-fold, respectively. In contrast, CDC2 expression dropped to roughly 0.44-fold relative to the control group following combined treatment, whereas ERDA or TCS alone decreased CDC2 expression to about 0.76-fold and 0.78-fold, respectively. These findings suggest that the enhanced effect of ERDA and TCS on G2/M phase arrest in A549 cells is associated with upregulation of p21 and downregulation of CDC2.

### ERDA combined with TCS inhibits migration and invasion of A549 cells

The migration and invasion of tumor cells are pivotal processes in cancer metastasis. To investigate the impact of ERDA combined with TCS on the motility of A549 NSCLC cells, wound healing and Transwell assays were conducted in this study. The wound healing assay revealed that treatment with ERDA and TCS in combination significantly impeded wound closure compared to both the control and single-treatment groups, indicating a reduction in the migratory capacity of A549 cells (Figure 4A and D). Consistently, Transwell assays demonstrated a substantial suppression of both migratory and invasive capacities in the ERDA+TCS co-treatment group. Quantitative analysis indicated a significant decrease in the number of migrated cells following combined treatment relative to control and single treatments (Figure 4B and E). Similarly, the number of invaded cells was markedly diminished after ERDA and TCS co-treatment (Figure 4C and F).

**Figure 4.**
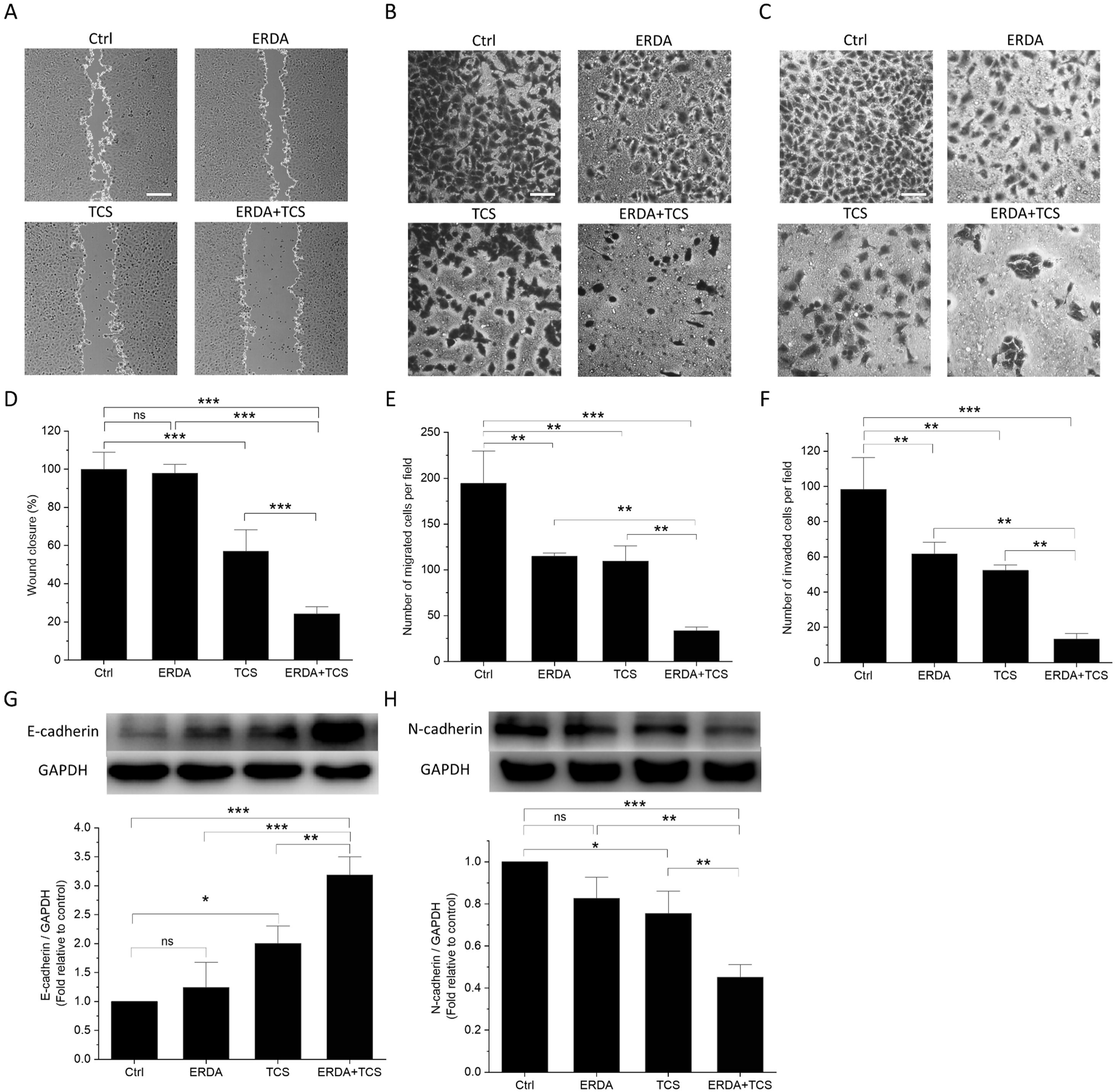
ERDA combined with TCS inhibits migration and invasion, and modulates the expression of EMT-related proteins in A549 cells. (A) Representative microscopic images from the scratch wound healing assay conducted on A549 cells at 24 h after the indicated treatments. Scale bar: 250 μm. (B) Representative images from the Transwell migration assay following the indicated treatments. Scale bar: 100 μm. (C) Representative images from the Matrigel-coated Transwell invasion assay after the indicated treatments. Scale bar: 100 μm. (D) Quantitative assessment of wound closure percentage. (E) Average number of migrated cells per field. (F) Average number of invaded cells per field. (G) Representative western blot bands and quantitative analysis of E-cadherin levels normalized to GAPDH. (H) Representative western blot bands and quantitative analysis of N-cadherin levels normalized to GAPDH. Data are expressed as mean ± SD from three independent experiments. Statistical differences between the treatment groups were evaluated using one-way ANOVA followed by Tukey’s post hoc test. Statistical significance is indicated as \**p* < 0.05, \*\**p* < 0.01, \*\*\**p* < 0.001; ns indicates not significant.

To further examine whether the decreased migration and invasion were accompanied by alterations in EMT-related protein expression, western blot analyses were performed to assess levels of the epithelial marker E-cadherin and the mesenchymal marker N-cadherin. As shown in Figure 4G, combined ERDA and TCS treatment significantly elevated E-cadherin expression to about 3.18-fold relative to the control, whereas ERDA or TCS alone raised E-cadherin levels by approximately 1.24-fold and 2.00-fold, respectively. In contrast, N-cadherin expression was notably reduced by the combination treatment to roughly 0.45-fold of control level, while ERDA or TCS alone decreased N-cadherin expression to about 0.83-fold and 0.75-fold, respectively (Figure 4H). These modulations were more pronounced in the combination treatment group than in either single-treatment group. Collectively, these results indicate that ERDA combined with TCS effectively suppresses the migratory and invasive capacities of A549 cells, an effect that correlates with the regulation of EMT-related protein expression.

### ERDA combined with TCS attenuates FGFR1/AKT/ERK signaling in A549 cells

To investigate the alterations in signaling pathways underlying the enhanced anticancer effects of ERDA in combination with TCS, the phosphorylation levels of FGFR1, AKT, and ERK were assessed via western blot analysis at 24 h after treatment. Phosphorylation levels were quantified as the ratio of phosphorylated protein to total protein and normalized to the control group. As shown in Figure 5A, treatment with ERDA alone lowered the p-FGFR1/t-FGFR1 ratio to about 0.55-fold of control level, while TCS alone reduced FGFR1 phosphorylation to roughly 0.68-fold of control level. Notably, the co-administration of ERDA and TCS resulted in the most substantial reduction in FGFR1 phosphorylation, lowering the p-FGFR1/t-FGFR1 ratio to approximately 0.23-fold relative to the control. This decrease was significantly more pronounced than that induced by either ERDA or TCS monotherapy, suggesting that TCS potentiates the inhibitory effect of ERDA on FGFR1 activation.

**Figure 5.**
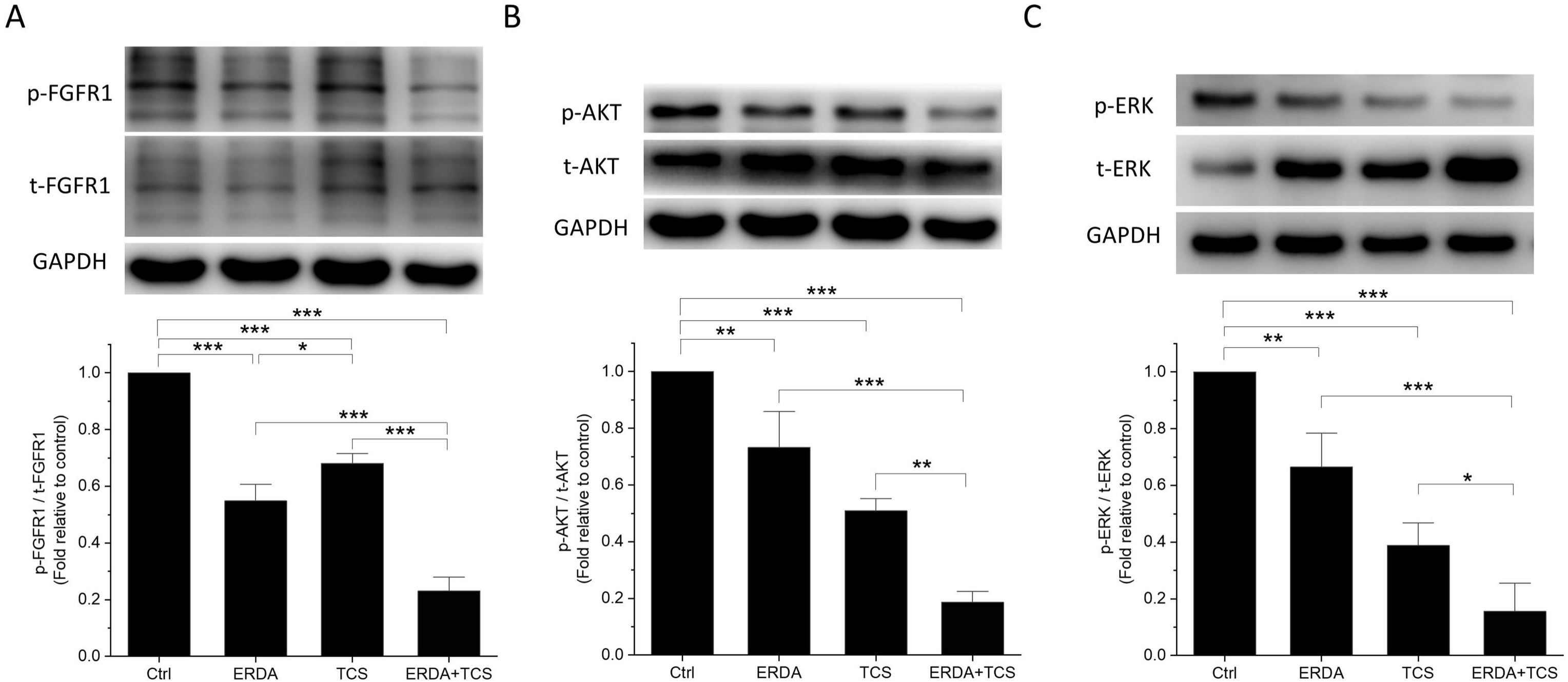
ERDA combined with TCS suppresses FGFR1/AKT/ERK signaling in A549 cells. Western blot analysis and quantitative evaluation of FGFR1, AKT, and ERK phosphorylation were performed at 24 h after treatment with vehicle control, ERDA, TCS, or the combination of ERDA and TCS. (A) Representative western blot bands and quantitative measurement of the p-FGFR1/t-FGFR1 ratio. (B) Representative western blot bands and quantitative measurement of the p-AKT/t-AKT ratio. (C) Representative western blot bands and quantitative measurement of the p-ERK/t-ERK ratio. GAPDH was used as the loading control. Relative phosphorylation levels were determined by calculating the ratio of phosphorylated protein to total protein amount and subsequently normalized to the control group. Data are expressed as mean ± SD from three independent experiments. Statistical differences between the treatment groups were evaluated using one-way ANOVA followed by Tukey’s post hoc test. Statistical significance is indicated as \**p* < 0.05, \*\**p* < 0.01, \*\*\**p* < 0.001.

We next examined the phosphorylation status of the downstream signaling mediators AKT and ERK. As shown in Figure 5B, treatment with ERDA or TCS alone significantly lowered the p-AKT/t-AKT ratio to about 0.73-fold and 0.51-fold of control level, respectively. The combination of ERDA and TCS further reduced AKT phosphorylation to approximately 0.19-fold relative to the control, representing a significantly greater reduction compared to either single treatment. Similarly, ERK phosphorylation was markedly inhibited by the combined treatment. Figure 5C shows that the p-ERK/t-ERK ratio observed after ERDA or TCS treatment alone dropped to around 0.67-fold and 0.39-fold of the control, respectively, whereas the combined treatment further decreased this ratio to about 0.16-fold of control level.

Collectively, these findings demonstrate that ERDA combined with TCS more effectively inhibits FGFR1 phosphorylation and its downstream AKT/ERK signaling pathway than either treatment alone. These signaling alterations may contribute to the enhanced anticancer effects observed in A549 cells.

## Discussion

In this study, we evaluated the combined effects of ERDA and TCS on A549 NSCLC cells. While FGFR-targeted therapies such as ERDA have demonstrated therapeutic potential, their efficacy is often constrained by the necessity for relatively high drug dosages and the development of therapeutic resistance. Previous reviews have shown that resistance to FGFR inhibitors can develop through various mechanisms, such as secondary mutations in the kinase domain, activation of alternative signaling pathways, adaptive reactivation of downstream survival signals, and drug sequestration, all of which may compromise the long-term efficacy of FGFR-targeted treatments [44,45]. Moreover, the FGF/FGFR signaling pathway has been linked to resistance against chemotherapy, radiotherapy, and targeted therapies in various cancer types [6]. Therefore, there is a compelling need to devise novel combination strategies that enhance anticancer efficacy while minimizing dependence on high-dose FGFR inhibition.

To address these challenges, combination approaches that integrate pharmacological agents with non-invasive physical stimuli have emerged as promising strategies to augment therapeutic outcomes without increasing drug-related side effects. Hyperthermia-based interventions have been extensively studied as adjunctive anticancer modalities and have been shown to sensitize tumor cells to chemotherapy, radiotherapy, immunotherapy, and targeted therapies through multiple mechanisms, including induction of cellular stress, disruption of DNA repair processes, modulation of mitochondrial function, and inhibition of pro-survival signaling pathways [29,46–48]. Moderate thermal exposure is particularly advantageous, as it enhances tumor cell susceptibility to anticancer agents while mitigating the deleterious effects associated with more intense thermal treatments. In addition to these general thermal sensitization effects, controlled hyperthermia may also alter membrane fluidity and permeability, thereby facilitating intracellular drug uptake and affecting membrane-related signaling processes [46,49]. In this context, TCS might transiently perturb the plasma membrane and cytoskeleton of A549 cells, potentially increasing the effective intracellular bioavailability of ERDA. Given that ERDA functions as a small-molecule kinase inhibitor, enhanced cellular uptake could potentiate its capacity to inhibit FGFR1 phosphorylation effectively.

Moreover, it should be noted that the repeated cycles of heating and cooling in TCS may cause intermittent stress to cells and their signaling pathways, making receptor tyrosine kinase signaling more susceptible to drug inhibition [41]. Therefore, the optimization of thermal exposure parameters is essential to maximize tumor suppression while minimizing adverse effects on normal cells. In this study, the combination of ERDA with TCS effectively inhibited the growth of A549 NSCLC cells, while exerting comparatively limited impact on the viability of normal lung fibroblasts. Compared to continuous hyperthermia, TCS may mitigate cumulative thermal stress while still maintaining thermal sensitization effects. In addition, the intermittent heating and cooling pattern of TCS may produce dynamic thermal perturbations that differ from those induced by sustained heating. Continuous thermal exposure is known to induce heat shock responses and thermotolerance, enabling cancer cells to adapt to prolonged stress [50]. In contrast, repeated thermal cycling may transiently disturb membrane-associated signaling complexes and stress-adaptive processes, thereby enhancing the susceptibility of receptor tyrosine kinase signaling to ERDA-induced inhibition. However, this hypothesis remains a speculation that requires further investigation by comparing TCS and continuous hyperthermia through time-course studies of heat shock protein expression and signaling recovery.

The interaction between ERDA and TCS should be analyzed quantitatively rather than solely described qualitatively. In this study, the combined treatment lowered the IC_50_ of ERDA in A549 cells from 8.02 μM to 4.36 μM, demonstrating that TCS enhanced the sensitivity of A549 cells to ERDA. More importantly, Bliss independence analysis revealed positive synergy scores across the range of ERDA concentrations, indicating a synergistic interaction under the Bliss model rather than a simple additive effect. These quantitative results provide stronger evidence for the sensitizing effect of TCS compared to descriptive comparisons alone. Since the Bliss model estimates the expected combined effect based on the assumption of independent treatment effects, the observed positive Bliss excess suggests that TCS confers an additional sensitizing effect beyond the anticipated independent effects of ERDA and TCS individually [51,52]. This finding is particularly significant for treatment strategies that combine a pharmacological inhibitor with a physical stimulus, as it implies that TCS functions not merely as an additive cytotoxic stressor but as a sensitizing modality that enhances the therapeutic effectiveness of FGFR inhibition.

The combination of ERDA and TCS showed stronger anticancer effects than either treatment alone. This combined treatment inhibited cancer cell proliferation and viability, concomitant with enhanced apoptosis, induction of G2/M cell cycle arrest, and suppression of migratory and invasive capabilities. At the molecular level, these effects correlated with diminished phosphorylation of FGFR1, as indicated by a reduced p-FGFR1/t-FGFR1 ratio, together with attenuated downstream signaling through ERK and AKT pathways. These findings suggest concurrent inhibition of the MAPK/ERK and PI3K/AKT pathways. While both ERDA and TCS individually significantly decreased AKT phosphorylation, their combination further reduced the p-AKT/t-AKT ratio to a level significantly lower than either treatment alone. This finding suggests that concurrent ERDA and TCS administration more effectively inhibits the PI3K/AKT survival pathway, underscoring the sensitizing role of TCS in A549 cells. Although this study did not incorporate FGFR1 knockdown, ligand stimulation, or rescue-based experiments, the molecular alterations observed align with known effects of inhibiting FGFR-related proliferative and survival signaling. FGFR activation is known to regulate downstream MAPK/ERK and PI3K/AKT pathways, which are critically involved in cellular proliferation, survival, migration, and invasion [39,40]. Therefore, despite the associative nature of the current mechanistic insights, the combined suppression of FGFR1 signaling, ERK/AKT pathway inhibition, induction of apoptosis, cell cycle arrest, and reduction in migratory and invasive behaviors support the conclusion that TCS enhances ERDA’s effectiveness by jointly inhibiting survival and cell cycle progression pathways.

The use of A549 cells is particularly pertinent because this cell line harbors a KRAS mutation, a genetic alteration commonly linked to activation of downstream MAPK/ERK and PI3K/AKT pathways [53,54]. This may partially account for the moderate inhibitory effects observed with ERDA monotherapy, as blocking an upstream receptor tyrosine kinase may not be enough to fully suppress downstream survival signaling in KRAS-mutant NSCLC cells [55]. Nonetheless, the combined treatment lowered phosphorylation levels of FGFR1, ERK, and AKT, indicating that TCS can increase ERDA sensitivity even in the context of KRAS-mutant signaling. To further examine whether the sensitizing effect of TCS was not restricted to A549 cells, we additionally evaluated cell viability in H460 cells, another KRAS-mutant NSCLC cell line. The inclusion of H460 cells provided additional evidence that the growth-inhibitory effects of ERDA combined with TCS may apply to other KRAS-mutant NSCLC models as well.

In NSCLC, the induction of apoptosis constitutes a major mechanism underlying anticancer efficacy and serves as an important indicator of treatment-induced tumor cell suppression [56,57]. In this study, the combination of ERDA with TCS resulted in an increased proportion of apoptotic cells, as evidenced by flow cytometric analysis. This apoptotic enhancement was accompanied by an elevated Bax/Bcl-2 ratio and increased expression of cleaved caspase-3, indicating activation of apoptosis-related signaling pathways and suggesting the involvement of mitochondrial apoptosis mechanisms. FGFR signaling and its downstream effectors, AKT and ERK, are well-established promoters of cell survival that inhibit apoptotic processes. Specifically, AKT signaling has been reported to attenuate apoptosis through phosphorylation and inactivation of pro-apoptotic proteins such as BAD and caspase-9, thereby maintaining mitochondrial integrity [58]. Concurrently, MAPK/ERK signaling modulates transcriptional programs linked to cellular proliferation and survival, including factors such as CREB and c-Myc [59,60]. Consequently, the observed inhibition of FGFR1/AKT/ERK signaling following combined treatment may enhance apoptotic response, suggesting that TCS may sensitize A549 cells to ERDA-induced apoptosis.

In addition to apoptosis, inhibition of cell cycle progression represents another crucial mechanism contributing to anticancer effects. Aberrant cell cycle progression is a fundamental driver of tumor growth and malignancy, rendering it a critical target for therapeutic intervention. Our results showed that co-administration of ERDA and TCS caused G2/M cell cycle arrest, concomitant with upregulation of p21 and downregulation of CDC2, indicating that disruption of cell cycle regulation contributes to suppress cell proliferation [59,61]. Previous research has reported that inhibition of downstream signaling pathways such as AKT and ERK can lead to cell cycle arrest via modulation of cyclin-dependent kinases [62], which is consistent with our findings. Moreover, it is known that p21’s regulation of cyclin B/CDC2 activity has been implicated in G2/M arrest in NSCLC cells [61], consistent with the role of p21 in inhibiting CDK1–cyclin B1-driven G2/M progression [63]. The induction of G2/M arrest may also be functionally associated with the enhanced apoptotic response observed after combined treatment. Notably, p21 functions not only as a regulator of CDK activity and G2/M transition but also acts as a context-dependent modulator of cell fate under conditions of cellular stress [64,65]. In this study, the observed upregulation of p21 alongside downregulation of CDC2 suggests that ERDA in combination with TCS disrupts the G2/M transition, potentially prolonging cellular stress and diminishing the capacity of A549 cells to resume proliferation. Under these circumstances, prolonged cell cycle arrest may synergize with suppressed AKT/ERK survival signaling to facilitate mitochondrial apoptosis-related alterations, such as an increased Bax/Bcl-2 ratio and activation of cleaved caspase-3. However, as markers of DNA damage were not assessed, the contribution of DNA damage accumulation to this process remains to be elucidated in future investigations. Collectively, these results support the role of TCS as a sensitizing modality that enhances ERDA-induced growth inhibition.

Apart from regulating cell survival and cell cycle progression, the combined treatment significantly inhibited cellular behaviors linked to metastatic potential, such as tumor cell migration and invasion. Although *in vitro* migration and invasion assays do not fully replicate the complexity of metastatic progression *in vivo*, they serve as valuable functional indicators of cancer cell motility and invasiveness. In this study, the combination of ERDA and TCS decreased the migratory and invasive capacities of A549 cells, as shown by wound healing and Transwell migration/invasion assays. These functional alterations were accompanied by changes in the expression of EMT-related proteins, notably an increase in E-cadherin and a decrease in N-cadherin levels. Mechanistically, FGFR signaling and its downstream effectors, AKT and ERK, have been implicated in the regulation of EMT-related processes, cytoskeletal remodeling, and cell motility [36,37,66]. Therefore, the observed reduction in FGFR1/AKT/ERK signaling following combined treatment may partly contribute to the reduced migratory and invasive phenotypes of A549 cells. These results indicate that ERDA combined with TCS suppresses migratory and invasive behaviors *in vitro*, potentially through modulation of EMT-related signaling pathways.

From a translational perspective, TCS may serve as a promising non-pharmacological adjuvant approach to enhance the efficacy of FGFR-targeted therapies while minimizing the need for higher drug dosages. However, the clinical application of localized thermal cycling in NSCLC necessitates careful consideration. Potential modalities for energy delivery include microwave hyperthermia, radiofrequency heating, or focused ultrasound thermal stimulation, depending on the tumor’s location and accessibility. For lung tumors, the delivery of thermal energy is technically challenging due to factors such as respiratory movement, rib cage shielding, and the air-filled nature of lung tissue, all of which can disrupt precise and uniform energy deposition [67–71]. Therefore, clinical application would necessitate accurate thermal dosimetry, image-guided intervention, compensation for respiratory motion, and optimization of heating and cooling cycles to achieve tumor-selective thermal modulation while protecting surrounding healthy lung tissue. Since the current investigation was conducted *in vitro*, further validation *in vivo* using NSCLC xenograft or orthotopic lung tumor models is essential to ascertain whether TCS can potentiate ERDA responsiveness, inhibit FGFR signaling, and enhance antitumor effects within a physiologically relevant tumor environment. To summarize the potential mechanisms underlying the combined effects of ERDA and TCS, a schematic model was developed based on the observed phenotypic and molecular data (Figure 6). This model suggests that ERDA combined with TCS reduces FGFR1 phosphorylation and attenuates downstream AKT and ERK signaling, thereby contributing to decreased cell viability, impaired colony formation, increased apoptosis, G2/M cell cycle arrest, and diminished migratory and invasive capabilities. However, this model remains hypothetical and requires further validation through approaches involving ligand stimulation, FGFR1 knockdown, or rescue experiments.

**Figure 6.**
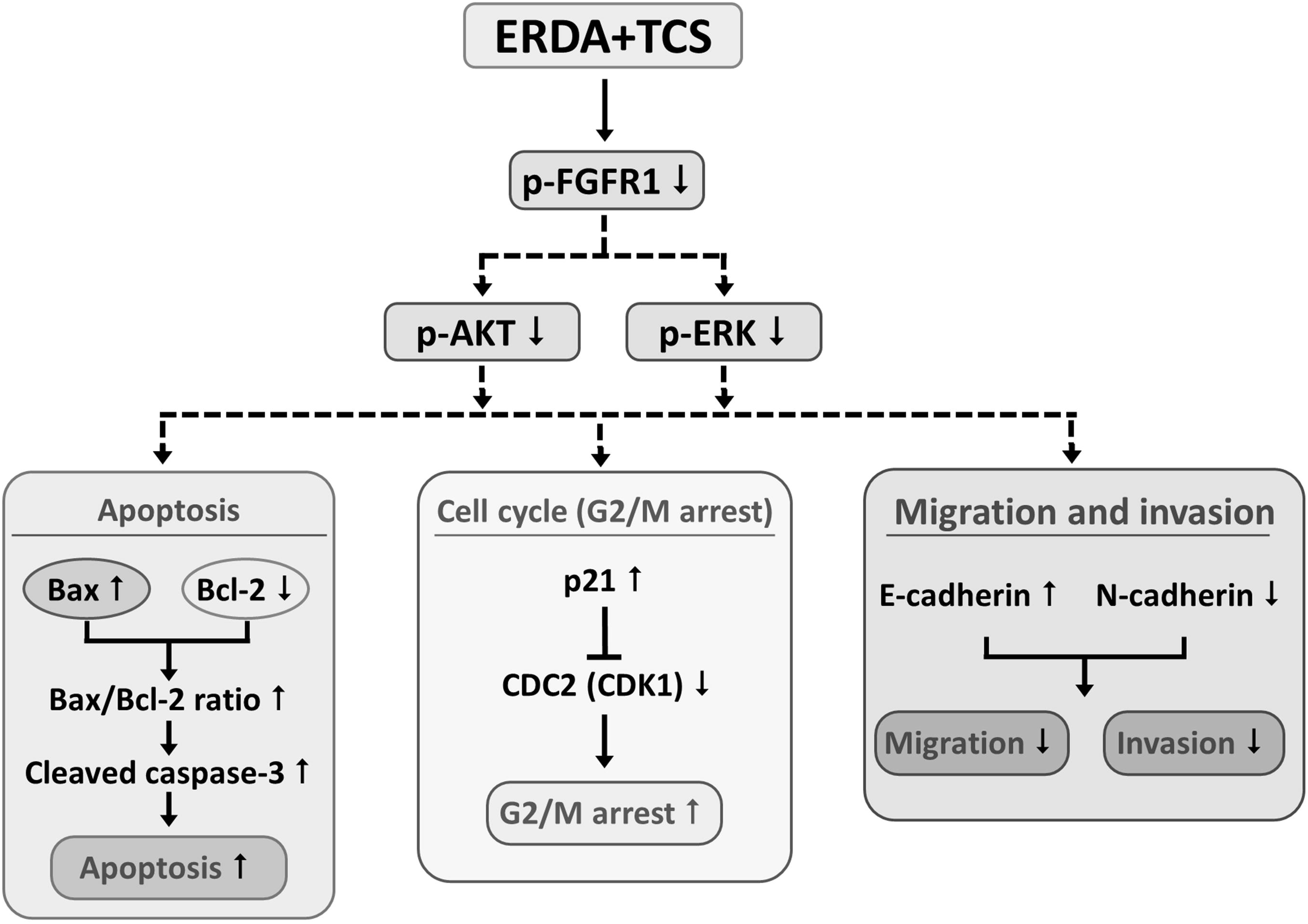
Proposed schematic model of the anticancer effects of ERDA in combination with TCS in A549 NSCLC cells. The combined treatment of ERDA and TCS was correlated with a reduction in FGFR1 phosphorylation, leading to a proposed suppression of downstream AKT and ERK signaling pathways. These signaling alterations were accompanied by an increased Bax/Bcl-2 ratio, elevated cleaved caspase-3 levels, upregulation of p21, downregulation of CDC2, as well as increased E-cadherin and decreased N-cadherin expression. Taken together, these molecular changes were associated with enhanced apoptotic activity, induction of G2/M cell cycle arrest, and diminished migratory and invasive capabilities. In the figure, solid arrows denote activation or promotion, blunt-ended lines represent inhibition, and dashed arrows indicate hypothesized relationships.

Overall, our findings support that TCS serves as a non-pharmacological sensitizing modality, boosting the anticancer effects of ERDA in A549 NSCLC cells *in vitro*. Instead of acting merely as an additive cytotoxic stimulus, TCS appears to enhance cancer cell vulnerability to FGFR inhibition by disrupting membrane-related signaling, stress response mechanisms, and downstream survival pathways. However, the present study is constrained by its *in vitro* experimental framework and mechanistic interpretations based primarily on correlative data. Future investigations are warranted to rigorously establish the causal role of FGFR-related signaling and to assess whether this combined treatment can enhance therapeutic effectiveness and safety in more physiologically relevant NSCLC models.

## Materials and Methods

### Cell culture

Human NSCLC cell lines A549 (cat. no. 60074) and H460 (cat. no. 60373), along with the normal lung fibroblast cell line IMR-90 (cat. no. 60204), were obtained from the Bioresource Collection and Research Center of the Food Industry Research and Development Institute. A549 cells were maintained in DMEM (Corning, Inc.) supplemented with 10% fetal bovine serum (FBS; HyClone; Cytiva) and 1% penicillin–streptomycin (Gibco; Thermo Fisher Scientific, Inc.). H460 cells were cultured in RPMI-1640 medium (Corning, Inc.) supplemented with 10% FBS and 1% penicillin–streptomycin. IMR-90 cells were maintained in EMEM (Corning, Inc.) supplemented with 10% FBS and 1% penicillin–streptomycin. All cell cultures were maintained in a humidified incubator at 37 °C with 5% CO₂. Cellular morphology was regularly assessed, and cells were utilized within a limited number of passages to ensure experimental consistency.

### Drug treatment and TCS exposure

ERDA (MedChemExpress) was dissolved in dimethyl sulfoxide (DMSO; Sigma-Aldrich; Merck KGaA) to prepare a 50 mM stock solution, which was stored at −20 °C. For experiments, this stock solution was diluted in culture medium to achieve the desired final concentrations. The DMSO concentration was kept consistent across all groups and did not exceed 0.04%. Cells were treated with either a vehicle control or ERDA at concentrations of 1, 2, 3, 5, 10, or 20 μM in the presence or absence of TCS. For combination treatments, TCS was administered 1 h prior to ERDA exposure. After treatment, cells were incubated at 37 °C for the designated durations before further analyses. Unless otherwise indicated, 3 μM ERDA was used for subsequent functional and molecular experiments.

The TCS parameters used in this study were based on our previous study [38]. Briefly, each TCS cycle comprised a 3 min heating phase followed by a 30 s cooling phase, with a total of 10 consecutive cycles applied. The peak temperature attained during each heating phase was approximately 44.2 °C. TCS was performed using a modified PCR system equipped with a water-resistant heating chamber, and the actual temperature at the bottom of the culture wells was continuously monitored using a needle thermocouple. The TCS protocol and a representative temperature profile are illustrated in Figure 7A and B. For continuous HTS, cells were maintained at around 44.2 °C for 30 min after reaching the target temperature.

**Figure 7.**
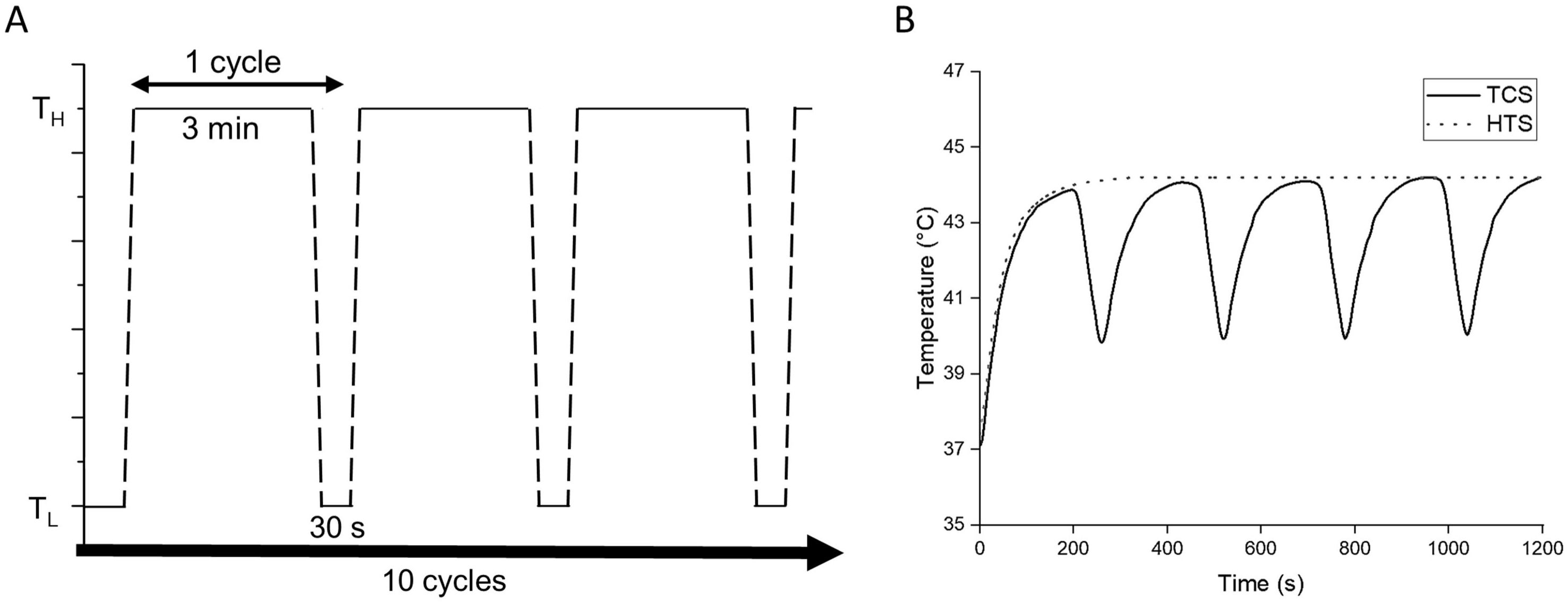
In vitro application of TCS and HTS. (A) Schematic representation of the heating and cooling phases used during TCS treatment, with T_H_ and T_L_ indicating the high-temperature (heating) and low-temperature (cooling) phases, respectively. (B) Sample temperature curves measured in the culture well during TCS and HTS exposure, recorded every 5 s with a needle thermocouple. For clarity, only a representative portion of the TCS cycles and the initial temperature profile of HTS are presented. TCS was performed for a total of 10 cycles, whereas HTS was maintained for 30 min once a stable temperature was achieved.

### Cell viability assay and cell morphology

Cell viability was assessed using an MTT assay (Sigma-Aldrich; Merck KGaA). Cells were seeded in 96-well plates at a density of 3 × 10³ cells per well and allowed to adhere for 24 h before treatment with drugs and/or TCS. Following the specified treatment durations, the culture medium was replaced with fresh growth medium containing 0.5 mg/mL MTT and incubated at 37 °C for 4 h. Subsequently, the MTT-containing medium was removed, and the resultant formazan crystals were dissolved in DMSO. Absorbance was measured at 570 nm using a Multiskan GO spectrophotometer (Thermo Fisher Scientific, Inc.), with background correction at 690 nm. For IC₅₀ determination, cell viability in each treatment condition was normalized to its corresponding 0 μM ERDA group. IC_50_ values were calculated using four-parameter logistic nonlinear regression analysis performed with GraphPad Prism 9. For morphological evaluation, A549 cells were examined and imaged at 48 h after treatment using an inverted phase-contrast microscope equipped with a Zyla 5.5 sCMOS camera (Andor Technology Ltd.).

### Colony formation assay

A549 cells were seeded at a density of 300 cells per 35-mm dish and allowed to adhere overnight. The cells were then treated with ERDA and/or TCS. After 24 h, the medium was replaced, and cells were cultured for an additional 10 days, with the medium refreshed every 3 days. Colonies were fixed with 4% paraformaldehyde (Sigma-Aldrich; Merck KGaA, Darmstadt, Germany) for 10 min at room temperature and stained with 0.1% crystal violet (Sigma-Aldrich; Merck KGaA) for 15 min at room temperature. Colonies were defined as clusters comprising at least 50 cells [72]. Colonies were imaged using a light microscope and counted manually. The number of colonies in each treatment group was normalized to that of the control group.

### Annexin V-FITC/PI apoptosis assay

Apoptotic cell death was evaluated utilizing an Annexin V-FITC apoptosis detection kit (BD Biosciences, Franklin Lakes, NJ, USA; cat. no. 556547) according to the manufacturer’s instructions. Briefly, A549 cells were exposed to ERDA, TCS, or their combination. After treatment, both floating and adherent cells were collected, washed twice with cold phosphate-buffered saline (PBS), and resuspended in binding buffer. The cells were then stained with Annexin V-FITC and PI and incubated for 15 min at room temperature in the dark. The stained cell populations were analyzed using a FACSVerse flow cytometer (BD Biosciences, Franklin Lakes, NJ, USA), and the data were processed with FlowJo software (version 10.9.0; FlowJo LLC, Ashland, OR, USA). Cells positive for Annexin V-FITC but negative for PI were classified as early apoptotic, while those positive for both Annexin V-FITC and PI were considered late apoptotic. The total apoptotic cell population was determined by summing the proportions of early and late apoptotic cells.

### Wound healing assay

A549 cells were seeded in 35-mm culture dishes and grown until they reached confluence. A linear scratch was created across the cell monolayer using a sterile 10-μL pipette tip [73]. Detached cells and debris were removed by gently washing the monolayer with PBS (HyClone; Cytiva, Marlborough, MA, USA). Cells were then cultured in fresh serum-free medium and treated with ERDA and/or TCS. Images of the wound areas were captured at 0 and 24 h after treatment using a Zyla 5.5 sCMOS camera (Andor Technology Ltd., Belfast, UK). The wound width was quantified using ImageJ software (version 1.51j8; National Institutes of Health, Bethesda, MD, USA), and wound closure was calculated as a percentage relative to the initial wound width.

### Transwell migration and invasion assays

Cell migratory and invasive capacities were evaluated utilizing Transwell inserts with 8-μm pores (Corning, NY, USA). For the invasion assay, the upper surface of each insert was pre-coated with Matrigel diluted at a ratio of 1:50 in ice-cold serum-free medium and incubated at 37 °C before cell seeding, whereas uncoated inserts were used for the migration assay. A549 cells were treated with the specified ERDA and/or TCS conditions for 24 h, then collected, washed, and resuspended in serum-free medium without drugs. A total of 1.0 × 10⁴ cells were seeded into the upper chamber of each insert, while the lower chamber contained medium supplemented with 10% FBS serving as a chemoattractant. No ERDA was added during the Transwell incubation period. Cells were incubated at 37 °C for 24 h for the migration assay or 48 h for the invasion assay. Non-migrated or non-invaded cells remaining on the upper membrane surface were carefully removed using a cotton swab. Cells that had migrated or invaded to the lower membrane surface were fixed with 4% paraformaldehyde for 10 min at room temperature and subsequently stained with 0.1% crystal violet for 15 min. Cells were counted in five randomly selected fields per insert, and the average number of cells per field was calculated. Three inserts were analyzed for each treatment condition in each independent experiment.

### Cell cycle analysis

A549 cells were collected at 24 h after treatment with ERDA and/or TCS, washed with PBS, and fixed in 70% ethanol at 4 °C for 30 min. The cells were then stained with PI and ribonuclease A (RNase A; Gibco, Thermo Fisher Scientific, Waltham, MA, USA) for 30 min at room temperature in the dark. Cell cycle distribution was determined using a FACSVerse flow cytometer (BD Biosciences, Franklin Lakes, NJ, USA), and the data were analyzed with FlowJo software (version 10.9.0; FlowJo LLC, Ashland, OR, USA).

### Western blot analysis

Unless otherwise specified, cells were treated with TCS and/or 3 μM ERDA, and proteins were collected at 24 h after ERDA treatment. Following treatment with ERDA and/or TCS, cells were rinsed with ice-cold PBS and lysed on ice for 30 min using RIPA lysis buffer (MilliporeSigma, Burlington, MA, USA) supplemented with protease and phosphatase inhibitor cocktails (Sigma-Aldrich; Merck KGaA). The cell lysates were clarified by centrifugation at 23,000 × g for 30 min at 4 °C, and protein concentrations in the supernatants were quantified via the Bradford assay (BioShop Canada Inc., Burlington, ON, Canada; cat. no. BRA222). Equal amounts of protein (20–40 μg) were resolved by 10% SDS-PAGE and subsequently transferred onto polyvinylidene fluoride (PVDF) membranes (MilliporeSigma). Membranes were blocked with 5% bovine serum albumin (BSA; BioShop Canada Inc.) in Tris-buffered saline containing 0.1% Tween-20 (TBST) for 1 h at room temperature, followed by overnight incubation at 4 °C with primary antibodies targeting p-FGFR1, FGFR1, p-AKT, AKT, p-ERK, ERK, Bax, Bcl-2, cleaved caspase-3, p21, CDC2, E-cadherin, N-cadherin, and GAPDH.

The primary antibodies used in this study included FGF receptor 1 (D8E4; cat. no. 9740), phospho-p44/42 MAPK (ERK1/2) (Thr202/Tyr204; cat. no. 9101), p44/42 MAPK (ERK1/2; cat. no. 4695), phospho-AKT (Ser473) (D9E; cat. no. 4060), AKT (cat. no. 9272), Bax (cat. no. 2772), and cleaved caspase-3 (Asp175; cat. no. 9661) obtained from Cell Signaling Technology (Danvers, MA, USA), as well as phospho-FGFR1 (Tyr653/654; cat. no. GTX133526), Bcl-2 [N1N2] (cat. no. GTX100064), CDC2 [N1] (cat. no. GTX108120), p21 Cip1 (cat. no. GTX100444), N-cadherin (cat. no. GTX127345), E-cadherin [HL1229] (cat. no. GTX636577), and GAPDH (cat. no. GTX100118) from GeneTex (Irvine, CA, USA). Primary antibodies were used at a 1:1,000 dilution. Following washing with TBST, membranes were incubated with horseradish peroxidase-conjugated secondary antibodies (Jackson ImmunoResearch, West Grove, PA, USA; cat. no. 111-035-003) at a 1:10,000 dilution. Immunoreactive bands were visualized using enhanced chemiluminescence (Advansta Inc., Menlo Park, CA, USA) and quantified utilizing an Amersham Imager 600 system (GE Healthcare, Chicago, IL, USA). Levels of phosphorylated proteins were normalized to their respective total protein levels, whereas the expression of other proteins was normalized to GAPDH. All quantified data were subsequently normalized relative to the vehicle-treated control group.

### Bliss independence model

The synergistic interactions between ERDA and TCS were assessed using the Bliss independence model. The inhibitory effect of each treatment was determined based on normalized cell viability data, where an effect value of 0 corresponds to no inhibition and a value of 1 corresponds to complete inhibition. The expected combined inhibitory effect was calculated using the formula: E_Bliss_ = E_A_ + E_B_ - (E_A_ × E_B_), where E_A_ and E_B_ denote the inhibitory effects of ERDA and TCS alone, respectively. Normalized viability values were expressed as fractions ranging from 0 to 1. The observed combined effect, E_observed_, was determined as 1 minus the normalized viability of the combination treatment group. Bliss synergy scores were calculated as follows: Bliss score = E_observed_ - E_Bliss_. A positive Bliss score indicates synergism, a score of zero indicates an additive or Bliss-independent effect, and a negative score denotes antagonism [51,52]. Data are presented as the mean ± SD from three independent experiments. The statistical significance of the Bliss synergy scores was evaluated using a one-sample t-test against a theoretical mean of zero.

### Statistical analysis

All data are expressed as the mean ± SD from at least three independent experiments unless otherwise specified. Statistical analyses were conducted using OriginPro 2022 software (version 9.9.0.225; OriginLab Corporation, Northampton, MA, USA). Differences between treatment groups were examined using one-way ANOVA followed by Tukey’s post hoc test. A p-value less than 0.05 was considered statistically significant.

## Conclusions

The combination of ERDA and TCS significantly enhanced the *in vitro* anticancer effects in A549 NSCLC cells, as evidenced by decreased cell viability and colony formation, increased apoptosis, induction of G2/M cell cycle arrest, and inhibition of migratory and invasive behaviors. Additional viability analyses in H460 cells suggested that the growth-inhibitory effects of this combination may also be applicable to other NSCLC cell lines. These effects were correlated with alterations in the expression of proteins involved in apoptosis, cell cycle regulation, and EMT process, along with a reduction in FGFR1/AKT/ERK phosphorylation levels. Notably, at the selected low concentration of ERDA, the combined treatment exhibited minimal cytotoxicity toward normal lung fibroblasts. These results suggest that TCS may serve as a potential sensitization strategy to enhance the anticancer activity of ERDA in NSCLC cells. Further investigations are warranted to elucidate the mechanistic role of FGFR signaling and to assess the *in vivo* efficacy, safety, and therapeutic potential of this combination approach.

## Acknowledgements

The authors gratefully acknowledge the technical support provided by the Research Core Facilities 3 Laboratory, Department of Medical Research, National Taiwan University Hospital, for assistance with flow cytometry analysis.

## Data Availability Statement

The data presented in this study are available upon request from the corresponding author.

## Author Contributions

Conceptualization, C.-Y.C.; methodology, H.-H.L., G.-B.L., and C.-Y.C.; validation, H.-H.L., Y.-W.W., G.-B.L., Y.K., and C.-Y.C.; formal analysis, H.-H.L., Y.-W.W., and C.-Y.C.; investigation, H.-H.L. and C.-Y.C.; resources, C.-Y.C.; data curation, H.-H.L., Y.-W.W., and C.-Y.C.; writing— original draft preparation, H.-H.L. and C.-Y.C.; writing—review and editing, H.-H.L. and C.-Y.C.; supervision, C.-Y.C.; funding acquisition, C.-Y.C. All authors have read and agreed to the published version of the manuscript.

## Institutional Review Board Statement

Not applicable.

## Informed Consent Statement

Not applicable.

## Abbreviations

CI: confidence interval
EMT: epithelial–mesenchymal transition
ERDA: erdafitinib
FGFR: fibroblast growth factor receptor
FGFR1: fibroblast growth factor receptor 1
FITC: fluorescein isothiocyanate
G0/G1: gap 0/gap 1 phase
G2/M: gap 2/mitosis phase
HTS: hyperthermia stimulation
IC_50_: half-maximal inhibitory concentration
NSCLC: non-small cell lung cancer
p-AKT: phosphorylated AKT
p-ERK: phosphorylated ERK
p-FGFR1: phosphorylated fibroblast growth factor receptor 1
PI: propidium iodide
RIPA: radioimmunoprecipitation assay
SCLC: small cell lung cancer
SD: standard deviation
SDS-PAGE: sodium dodecyl sulfate-polyacrylamide gel electrophoresis
TBST: Tris-buffered saline with Tween-20
TCS: thermal cycling stimulation
t-AKT: total AKT
t-ERK: total ERK
t-FGFR1: total fibroblast growth factor receptor 1

## Supplementary materials

**Figure S1.**
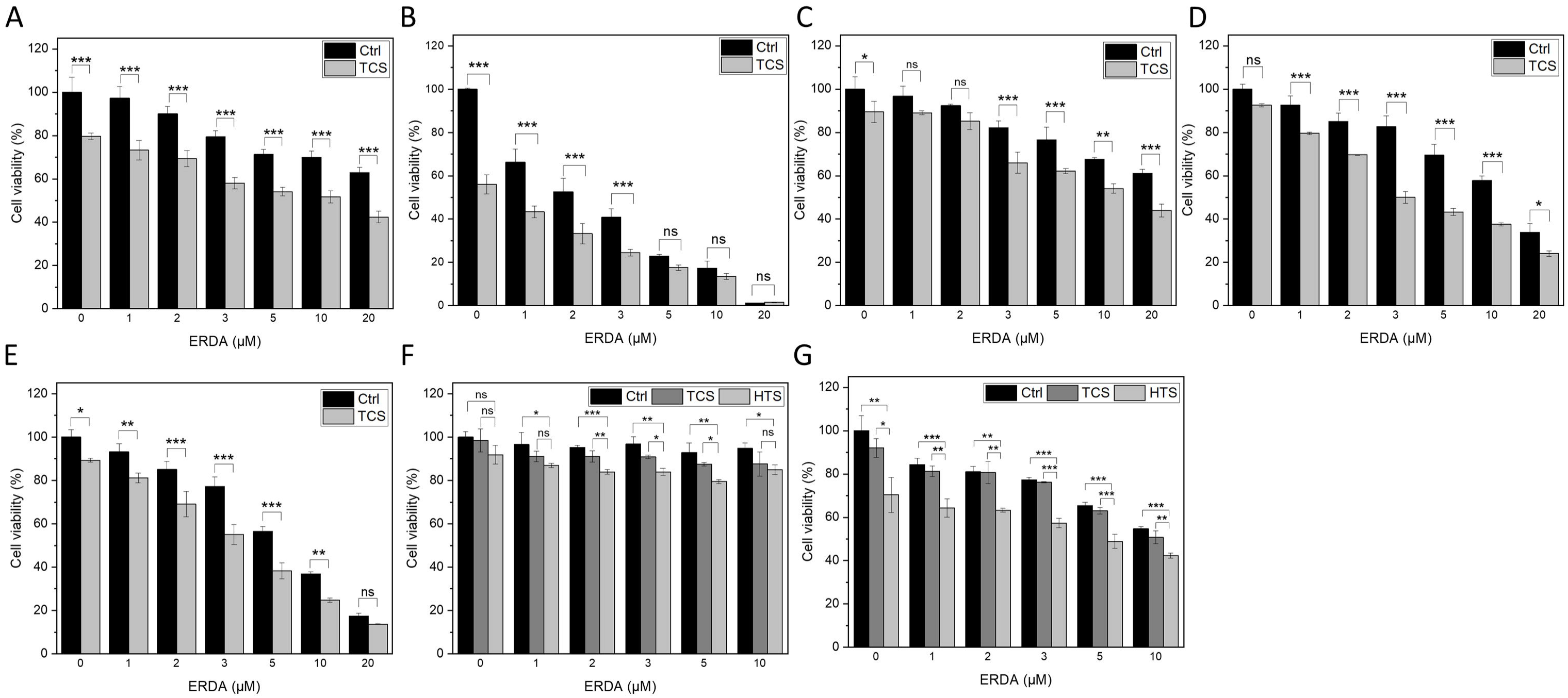
Time-dependent effects of ERDA and TCS on the viability of NSCLC (A549 and H460) and normal lung fibroblast (IMR-90) cells. The effects of ERDA (0–20 μM), administered alone or in combination with TCS, on the viability of A549 cells at 24 h (A) and 72 h (B), and H460 cells at 24 h (C), 48 h (D), and 72 h (E) after treatment were assessed using the MTT assay. The effects of ERDA (0–10 μM), administered alone or in combination with TCS or HTS, on the viability of IMR-90 cells at 24 h (F) and 72 h (G) after treatment were also assessed using the MTT assay. In all panels, 0 μM ERDA corresponds to the vehicle control, TCS alone or HTS alone, as indicated. Data are expressed as mean ± SD from three independent experiments. For each ERDA concentration, differences between the indicated treatment groups were evaluated using one-way ANOVA followed by Tukey’s post hoc test. Statistical significance is indicated as \**p* < 0.05, \*\**p* < 0.01, \*\*\**p* < 0.001; ns indicates not significant.

